# Tree ring analysis of the Amazon’s tallest trees reveals age and centuries of carbon capture

**DOI:** 10.64898/2026.12.29.777327

**Authors:** Daniela Granato, Robson B. de Lima, Diego Silva da Silva, Cinthia Pereira de Oliveira, Jose Jussian da Silva, Susan Trumbore, Eric Bastos Görgens

## Abstract

The discovery of giant trees in the Amazon has raised fascinating questions about their history and biology. Their ability to reach great heights has shed new light on their ecological importance and their role in the global carbon cycle.

By combining tree ring analysis, radiocarbon dating, and direct field-measured variables, researchers have begun to answer questions about these century-old trees.

The tallest tree recorded is estimated to be 634 years old. The annual carbon intake of one of those big trees is equivalent to the carbon stored in hundreds of young trees (global average). The tree ring analysis offers a broader view of carbon absorption rates over time.

This study adds another chapter to the story of the Amazon’s giant trees, offering the first perspective on tree age and shedding light on the annual CO_2_ intake behind these giants over the last 200 years.

**Societal Impact Statement:** Tree rings combined with carbon dating show that the tallest tree in the Amazon is over 600 years old. Each of these centuries-old giants has accumulated enough carbon to equal 1 hectare of intact Amazonian forest and absorbs roughly 1 metric ton of CO_2_ every year. Beyond their ecological role in forest structure and biodiversity, they play a disproportionate role in stabilizing the global climate. Quantifying their immense value in terms of carbon highlights the urgent need for specific conservation policies that protect giant trees in old-growth forests against deforestation and climate-related threats.

## 1. Introduction

The giant trees found in the northeastern Amazon have recently become known to the public as the largest individual carbon-storing organisms in the entire basin (Gorgens et al., 2019). That region has the highest aboveground biomass within the Amazon basin and is estimated to provide a large sink for atmospheric carbon (C) (Ometto et al., 2023; de Lima et al., 2025). Despite large trees playing an outsized role in forest carbon cycling, their life trajectories remain poorly understood. *Dinizia excelsa*, towering above the dense Amazonian canopy, seems to exemplify the ecological strategy of a light-demanding emergent species (Gorgens et al., 2019).

Its remarkable trajectory to becoming one of the tallest trees in the rainforest is deeply intertwined with forest disturbance dynamics; the species seems to rely on the formation of large canopy gaps to secure the high levels of solar radiation required for seedling establishment and rapid vertical growth (Neves et al., 2026). *D. excelsa* outcompetes its shade-tolerant neighbors by taking advantage of these short bursts of light. It eventually breaks through the continuous upper stratum to take over the emergent layer (Gorgens et al., 2019). Once established in this uppermost tier, it secures unhindered access to sunlight, allowing it to sustain its monumental size and contribute disproportionately to the structural complexity and aboveground biomass of the old-growth Amazon forest.

Its high-density wood leads to significant aboveground biomass accumulation over time (Ometto et al., 2023), of which roughly 50% is C. However, questions about the species’ life strategy, ecology, longevity, and resilience to natural disturbances remain open. Dendrochronology provides access to their remarkable trajectories. However, not all tropical trees form easily identifiable growth rings, but radiocarbon dating, used as an independent chronological check, can confirm annual ring formation (Vieira et al., 2005). By analyzing tree ring growth patterns, researchers can estimate tree ages and other annual growth parameters, such as estimates of growth and biomass accumulation over time. This study brings the first clues, combining tree ring science, radiocarbon analysis, and field-measured dendrometric variables to assess the ages and growth behavior of two of the tallest *Dinizia excelsa* trees growing in the northeastern Amazon.

## 2. Materials and Methods

During a 2023 field expedition to the Paru State Forest, in the Jari River Valley, we collected one core sample from each of the two largest *Dinizia excelsa* trees (82 and 89 meters in height; 292.8 and 315.3 cm in diameter, respectively). We collected both DBH and tree-core samples above the buttresses, at 3 meters in height in the tallest *Dinizia* tree and at 5 meters in height in the second-largest *Dinizia* tree. We processed them in the tree ring laboratory at the University of Arkansas. We performed tree ring counts on wood samples to estimate age. We used the 10 dated segments from about 1960 to 2023, and the wood closest to the pith for radiocarbon extraction and dating. We used the Duncan method (1989) to estimate the number of missing rings to the pith, using a conservative average of the 10 innermost rings in both tree cores. This approach carefully balances potential juvenile growth surges against unobserved suppression phases across the missing radius.

We used data from 14 living *Dinizia excelsa* trees growing in forests in the Jary River valley, deposited in the ForestPlots.net database (Lopez-Gonzalez et al., 2011; www.ForestPlots.net), to fit a model and project annual tree height from ring-width measurements. A non-linear least-squares (NLS) model using a modified hyperbolic Michaelis-Menten function was used to estimate the parameters for annual height estimation for each tree. The model was anchored with a fixed intercept of 1.3 meters to reproduce the standardized baseline height where DBH measurements are taken (Height = 1.3 + (a *DBH)/(DBH + b), where a is the theoretical maximum asymptotic height contribution above breast height; and b = half-saturation diameter milestone).

We used annual diameter and height, along with *Dinizia* wood density, in the pantropical allometric equation developed by Chave et al. (2014; AGB = 0.0673 × (0.83D^2^H)^0·976^) to calculate annual aboveground biomass. This study used three basic wood densities of *Dinizia excelsa* (0.79, 0.83, and 0.94 g/cm^3^; Fischer et al., 2026). We calculated the carbon dioxide sequestered by the two *Dinizia* trees using total accumulated dry biomass (mdry) converted to elemental carbon mass (C), applying the standard carbon fraction of 0.47 for aboveground biomass (IPCC, 2006). The equivalent mass of atmospheric CO_2_ removed was obtained by multiplying the resulting mass of carbon by the ratio of the molecular mass of CO_2_ and carbon (44/12 ≈ 3.67).

All statistical analyses were performed using R (version 4.4.1, R Foundation for Statistical Computing, Vienna, Austria).

## 3. Results

The tree ring count indicated the presence of 237 and 224 rings in the *D. excelsa* wood samples taken from trees 82 and 89 meters tall, respectively. Because *Dinizia* wood is very dense, the coring equipment gave out halfway through the center of both trees and was damaged beyond repair; therefore, both samples fell far short of reaching the pith, missing more than 100 cm of inner wood during sampling. Radiocarbon dating of tree rings from about 1960 to 2023 and the innermost rings of both trees (~1800s) confirmed the dates and annual ring formation in *D. excelsa* (Figure 1). Both *Dinizia* trees grow at a radial increment rate of 1.8 mm per year (from the 19th century onwards). To estimate the remaining rings to the pith, we used the 10 innermost rings, which provided conservative annual growth rates of 4.52 and 2.74 mm per year (82 and 89, respectively). The results estimated ages of 456 and 634 years for 82- and 89-meter-tall trees, respectively.

**Figure 1:**
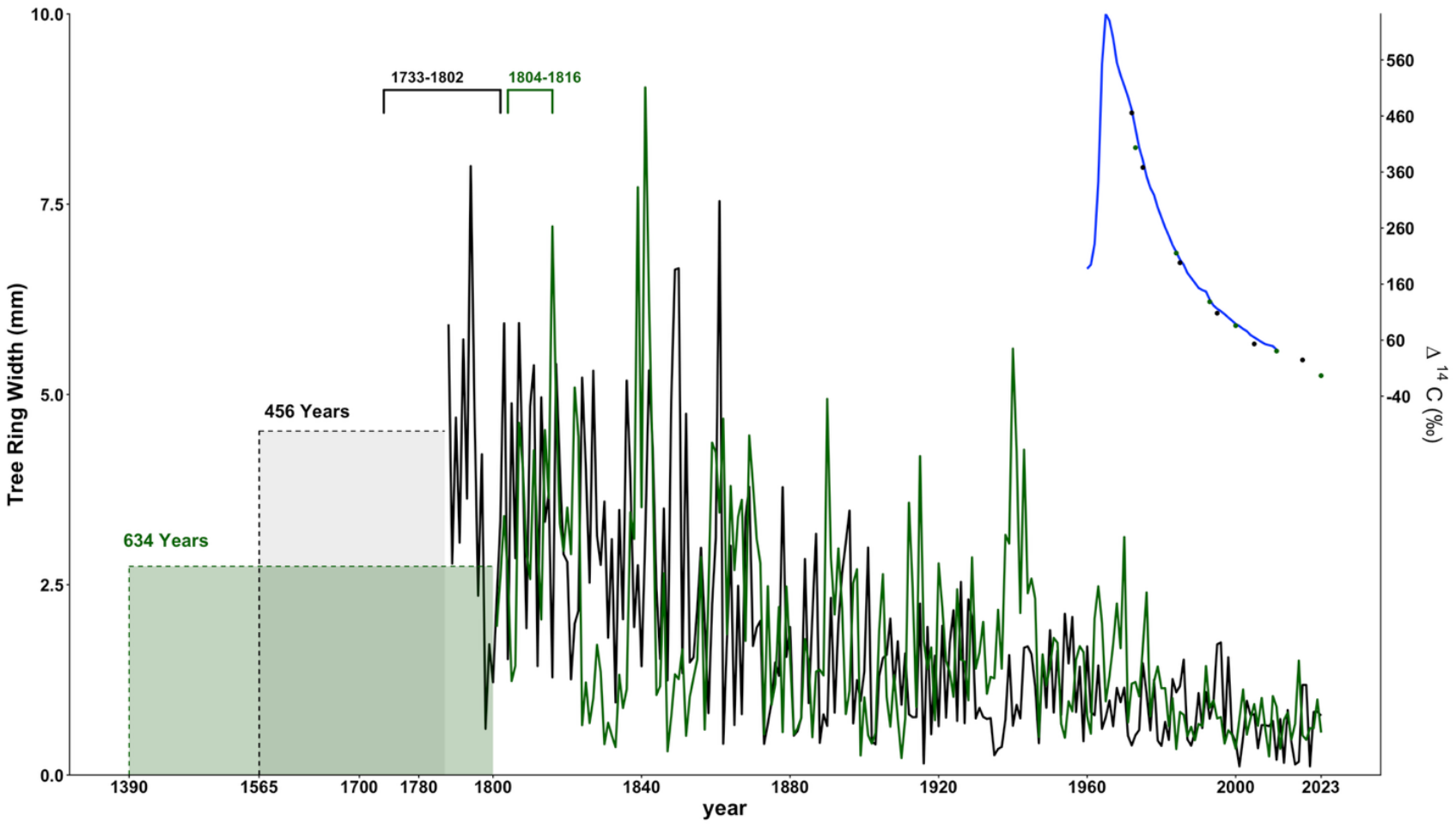
Growth-ring width measurements for both *Dinizia excelsa* trees, along with their respective age estimates (black line for the 82-meter tree and green line for the 89-meter tree). Dated wood samples (~1960–2023 period) showing atmospheric ^14^C values for Southern Hemisphere zones 1–2 (blue line) in which the black dots represent dated samples from the 82-meter *D. excelsa* and green dots from the 89-meter *D. excelsa*. Brackets show the inner wood samples and their respective calibrated dates. The baseline atmospheric CO2 bomb-spike curve for Southern Hemisphere Zone 1–2 calibration from Hua et al. (2021).

*Dinizia* tree height is strongly related to DBH (n = 14 trees; r = 0.96, p *<* 0.001), allowing projection of annual tree height with a small window error of 4.12 meters over their lifespan. The model allowed year-by-year growth projection without artificially inflating the heights of midsized trees. The analysis shows that over the last 200 years (considering only the period when tree ring measurements are available), a giant *Dinizia* tree has been accumulating an annual average biomass that ranges between 608.12 - 782 kg (considering the range of wood densities described in the methods). That translates to an annual average of sequestered CO_2_ that ranges between 1049 - 1349 kg. Annual CO_2_ intake by each *Dinizia* is shown in Figure 2.

**Figure 2:**
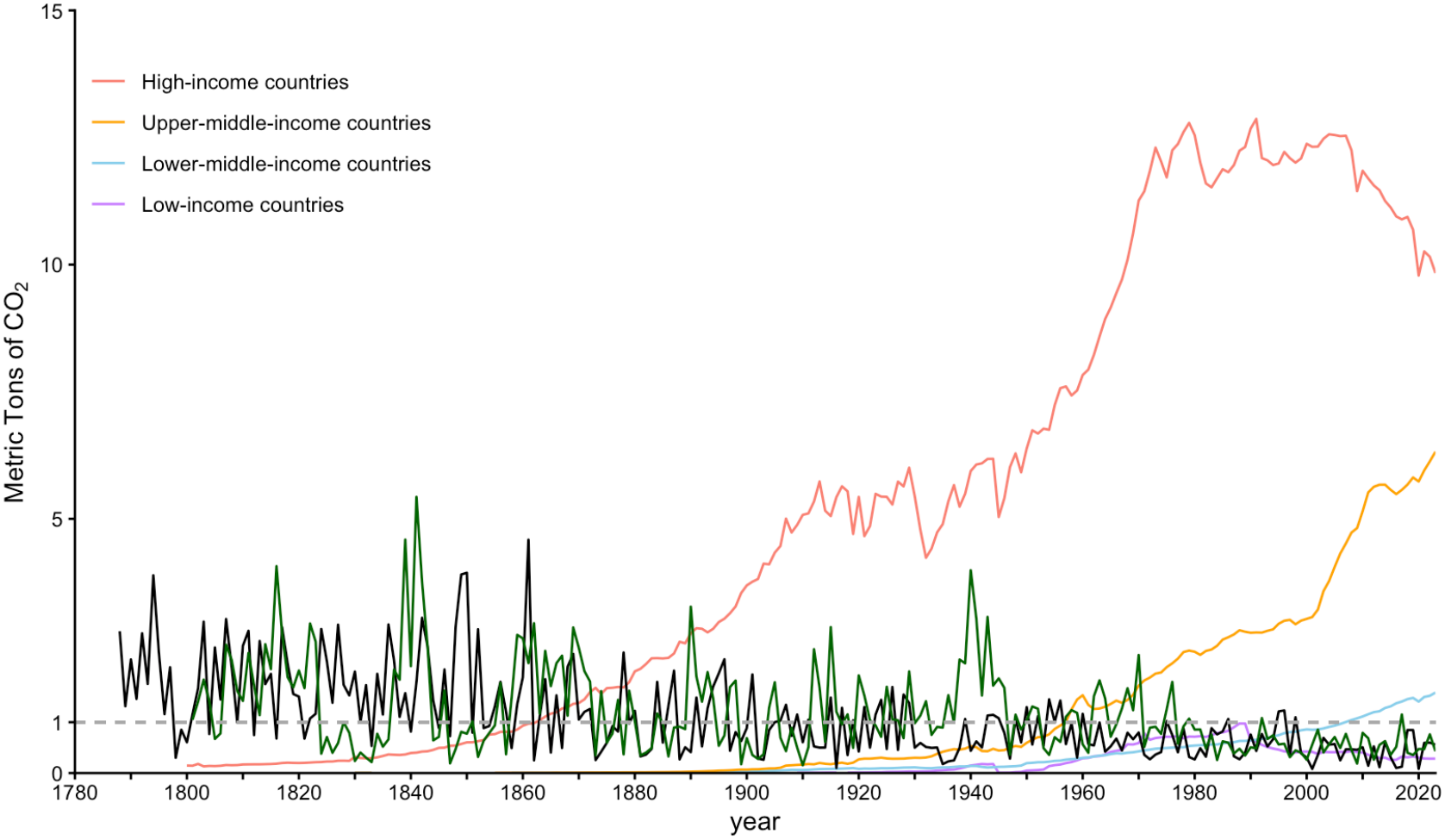
Annual CO_2_ intake by two *Dinizia excelsa* trees (black line: 82-m-tall tree; green line: 89-m-tall tree) relative to annual per capita anthropogenic CO_2_ emissions stratified by World Bank country income groups. Data source: Our World in Data 2024, adapting primary metrics from the Global Carbon Project. The dashed gray line represents an average of 1 metric tonne per year.

## 4. Discussion

The results we present here are valuable and unprecedented for two main reasons. The area where the tallest tree stands is isolated and mountainous; because of physical limitations and dangerous encounters with poisonous animals, researchers had to undertake multiple expeditions just to find it. When they finally did so in 2019 (Gorgens et al., 2019), questions about these trees’ ages and life trajectories arose not only among researchers but also among the general public, who became the primary group advocating for the conservation of the Amazon’s giant trees. Furthermore, the exceptionally high wood density of *Dinizia excelsa* in that area limits field dendrochronological sampling on living trees (Fischer et al., 2026). The field crew had to hike 23 km into rugged forest terrain while carrying heavy equipment. Therefore, the questions we are answering by combining tree ring science and radiocarbon dating field measured variables are valuable precisely for these reasons.

The age estimates for both *Dinizia* trees are based on conservative annual averages that exceed their overall mean ring widths. Given the large gap in missing wood, uncertainty in the true age remains. Our estimates are based on two hypotheses. Periods of suppressed growth may have occurred, which could have resulted in an underestimation of the number of missing rings. Juvenile tree rings, on the other hand, are often biologically wider than those at later stages of life, and an overestimation in that specific zone would normally offset the underestimation caused by hidden phases of suppression. The final count often comes close to reality and relies on concrete data rather than hypothetical estimates.

Therefore, the largest living organism inhabiting the Amazon rainforests is estimated to be 634 years old. The second giant tree analyzed in this study is estimated to be 456 years old. These ages align with estimates for large emergent trees reported by Vieira et al. (2005) and provide the first clues of a temporal perspective on how long these trees take to reach exceptional dimensions and become natural record-breakers.

Over the past 200 years, *Dinizia* trees have been sequestering an average of 1,150 kg of CO_2_ per year. This annual sequestration stems from its high growth rates— especially in the early stages, when tree rings could be measured—but, more importantly, from its high wood density (Fischer et al., 2026). Natural growth trends are seen in both trees and follow the expected behavior of trees growing in natural and undisturbed old growth forests (Fritts, 1976). What we have learned from this preliminary analysis is that *Dinizia* tree’s capacity for locking up carbon is exceptionally high at early ages, showing decreasing trends from the 1980s onwards. Little is known about *Dinizia excelsa* growth behavior, but the decreasing trend seen could be age or climate related, and more studies are needed to expand our knowledge of that. To date, the tallest *Dinizia excelsa* tree has stored 338 metric tons of AGB, equivalent to the carbon contained in 1 hectare of Amazonian old-growth forest.

“General Sherman” is the largest tree on Earth and is estimated to have stored about 1,400 metric tons of CO_2_ over its 2,200-year lifespan (Stephenson, 2000; Stephenson et al., 2014). The annual rate of carbon sequestration varies depending on the tree’s age, climate, and environmental factors. The total accumulated biomass and stored CO_2_ may overestimate actual values because of wood decomposition and internal cavities. However, we saw no cavities in either of the two *Dinizia* trees during wood sample collection.

Stephenson et al. (2014) drew our attention to the fact that large, old trees do not represent senescent carbon stocks but instead actively sequester large amounts of carbon compared with smaller trees. In fact, considering the annual accumulated AGB biomass, one *Dinizia* tree stores as much CO_2_ as ~ 40 mature oak trees, ~ 45-50 average mature trees, and ~ 150-333 young trees (Rowntree and Nowak, 1991; Nowak and Crane, 2002). Even in its advanced stage of life (1960–2023), a 634-year-old *Dinizia* stores as much CO_2_ as ~ 55 young trees (Rowntree and Nowak, 1991).

The environmental footprint of these giants in the northeastern Amazon is remarkable, and—were it not for high levels of industrialization—a single *Dinizia* tree would be more than enough to offset an individual’s average CO_2_ emissions (Figure 2). Thus, a 634-year-old *Dinizia* has lived long enough to offset the emissions of more than one average person over its lifespan. What would that mean if we accounted for the current population of multi-sized and aged *Dinizia* trees in terms of annual carbon intake? More importantly, what are the implications of mortality risk during extreme drought (Stovall et al., 2019), as the global mortality of large trees has been increasing (International Tree Mortality Network, 2025)? Nonetheless, there is sufficient evidence to rank these gigantic *Dinizia* trees among the largest living carbon-sequestering organisms ever to exist on Earth.

We hope these findings will fill gaps in understanding the role of these giant Amazonian trees in global carbon dynamics, providing more precise estimates of their initial contributions as a carbon sink. This will allow us to project across a larger number of *Dinizia* trees and assess what this would represent in terms of tropical forests’ contribution on a global scale.

## Acknowledgements

Research funding was provided by the U.S. National Science Foundation (Grant AGS-1501321; 2002374; AGS-2347844; AGS-2347845). EBG is supported by CNPq grant 306386/2022-4. RBL is supported by Conselho Nacional de Desenvolvimento Científico e Tecnológico (Processes 301432/2022-8; 446035/2024-6) and Universidade do Estado do Amapá (Processes 0022.0279.1202.0018/2021). Data collection was supported by Amazon Fund grant 14.2.0929.1 and USAID grant AID-OAA-A-11–00012. We also thank Anderson Pedro Bernardina, João Matos, Rafael Aleixo, Fernando Gadelha, the Iratapuru community, and the Ministério Público do Amapá for their assistance with the fieldwork. We thank Marcelino Carneiro Guedes and Embrapa Amapá for providing access to the laboratory facilities. We performed tree ring analysis at the Tree Ring Laboratory at the University of Arkansas. We thank David Herrera Ramirez, the Max Planck Institute of Biochemistry, and the Radiocarbon Dating Lab at UGA for the radiocarbon analysis.

## 6. Author contributions

DG conceived the study, planned and conducted the fieldwork, performed the tree ring analysis and the analyses presented in the article, and drafted the manuscript in collaboration with all authors. EBG extensively reviewed the manuscript, providing valuable contributions to the final version. RBL, DAS, CP, and JJS supported the fieldwork and contributed to the final review and editing. ST supported the radiocarbon analysis and contributed to the final review and editing.

## 7. Data availability statement

All data produced in this manuscript will be deposited, along with the inventory data used for the tree ring analysis, at https://robson-lima2023.github.io/page-gigaflor/data.html.

## 9. Plant Material and Ethics Statement

The wood samples from the two *Dinizia excelsa* trees used in this study were collected from Floresta Estadual do Paru/Pará, Brazil, under the authority of collection permit number 86502-1, issued by the Instituto Chico Mendes de Conservação da Biodiversidade (ICMBio), and 04/2023, issued by the Instituto de Desenvolvimento Florestal e da Biodiversidade do Estado do Pará (Ideflor-Bio), respectively. Field collection strictly complied with relevant institutional, national, and international guidelines, adhering to the IUCN Policy Statement on Research Involving Species at Risk of Extinction and the Convention on the Trade in Endangered Species of Wild Fauna and Flora (CITES). The plant material was formally identified by José Jussian da Silva/Forest Engineer, Instituto Federal do Amapá (IFAP). A specimen of the botanical material has been deposited at the Laboratório de Floresta/IFAP, Brazil. The wood samples are deposited at the University of Arkansas Museum under the accession number 2023-207. Both are accessible to the public.

## References

Chave J, Réjou-Méchain M, Búrquez A, Chidumayo E, Colgan MS, Delitti WBC, Duque A, Eid T, Fearnside PM, Goodman RC et al. 2014. Improved allometric models to estimate the aboveground biomass of tropical trees. Global Change Biology 20: 3177–3190.

de Lima RB, da Silva DAS, Nunes MH, de Lima Bittencourt PR, Groenendyk P, de Oliveira CP, Granato-Souza D, Caraciolo Ferreira RL, Aleixo da Silva JA, Aguirre-Gutiérrez J et al. 2025. Mapping the density of giant trees in the Amazon. New Phytologist 249: 152–168.

Duncan RP. 1989. An evaluation of errors in tree age estimates based on increment cores in Kahikatea (Dacrycarpus dacrydioides). New Zealand Natural Sciences 16: 31–37.

Fischer FJ, Chave J, Zanne A, Jucker T, Fajardo A, Fayolle A, Ferreira de Lima RA, Vieilledent G, Beeckman H, Hubau W et al. 2026. Global Wood Density Database v.2 (GWDD v.2) [Dataset]. Zenodo. 10.5281/zenodo.18262736

Fritts HC. 1976. Tree rings and climate. London, UK: Academic Press.

Gorgens EB, Motta AZ, Assis M, Nunes MH, Jackson T, Coomes D, Rosette J, Aragão LEOC, Ometto JP. 2019. The giant trees of the Amazon basin. Frontiers in Ecology and the Environment 17: 373–374.

Hua Q, Turnbull JC, Santos GM, Rakowski AZ, Ancapichún S, De Pol-Holz R, Hammer S, Lehman SJ, Levin I, Miller JB et al. 2021. Atmospheric radiocarbon for the period 1950–2019. Radiocarbon 64: 723–745.

International Tree Mortality Network. 2025. Towards a global understanding of tree mortality. New Phytologist 245: 2377–2392.

IPCC (Intergovernmental Panel on Climate Change). 2006. 2006 IPCC guidelines for national greenhouse gas inventories, vol. 4: Agriculture, forestry and other land use (HS Eggleston, L Buendia, K Miwa, T Ngara, K Tanabe, Eds). Hayama, Japan: Institute for Global Environmental Strategies.

Lopez-Gonzalez G, Lewis SL, Burkitt M, Phillips OL. 2011. ForestPlots.net: a web application and research tool to manage and analyse tropical forest plot data. Journal of Vegetation Science 22: 610–613.

Neves RLP, Schwartz G, Lopes JCA, Dionisio LFS. 2026. Postharvest silviculture influences survival, growth and projected biological rotation of Dinizia excelsa in Amazonian logging gaps. Journal of Sustainable Forestry 45: 1474–1494.

Nowak DJ, Crane DE. 2002. Carbon storage and sequestration by urban trees in the USA. Environmental Pollution 116: 381–389.

Ometto JP, Gorgens EB, De Souza Pereira FR, Sato L, De Assis MLR, Cantinho R, Longo M, Jacon AD, Keller M. 2023. A biomass map of the Brazilian Amazon from multisource remote sensing. Scientific Data 10: 668.

Our World in Data. 2024. CO2 and Greenhouse Gas Emissions Dataset [Dataset]. GitHub. https://github.com/owid/co2-data [accessed 1 August 2026].

R Core Team. 2026. R: a language and environment for statistical computing. Vienna, Austria: R Foundation for Statistical Computing. https://www.R-project.org/ [accessed April 2026].

Rowntree RA, Nowak DJ. 1991. Quantifying the role of urban forests in removing atmospheric carbon dioxide. Journal of Arboriculture 17: 269–275.

Stephenson NL. 2000. Estimated ages of some large giant sequoias: General Sherman keeps getting younger. Madroño 47: 137–141.

Stephenson NL, Das AJ, Condit R, Russo SE, Baker PJ, Beckman NG, Coomes DA, Lines ER, Morris WK, Rüger N et al. 2014. Rate of tree carbon accumulation increases continuously with tree size. Nature 507: 90–93.

Stovall AEL, Shugart H, Yang X. 2019. Tree height explains mortality risk during an intense drought. Nature Communications 10: 4385.

